# Simultaneous exposure to multiple antibiotics steers resistance evolution toward costly adaptations

**DOI:** 10.64898/2026.12.14.773870

**Authors:** Ciaran Gilchrist, Jennifer T. Pentz, Axel Karlsson, Eric Libby, Peter A. Lind

## Abstract

Evolution of multidrug-resistant bacteria threatens modern medicine, making optimization of existing antibiotics important. Combination treatments can increase effectiveness and reduce resistance development, but their effects on the evolutionary trajectories of resistant populations are not well understood. Adaptation to multiple simultaneous stresses is predicted to promote general resistance mechanisms with pleiotropic effects resulting in fitness trade-offs in the absence of antibiotics and more cross-resistance. To test these predictions, we subjected two strains of *Pseudomonas aeruginosa* to laboratory experimental evolution under either sequential addition or simultaneous exposure to three clinically relevant antibiotics from different classes. Both treatments resulted in mutants with similar levels of resistance to the antibiotics used and comparable cross-resistance patterns. However, only the combination treatment consistently resulted in multidrug-resistant mutants with low growth rates (average 36% of wild type) in antibiotic-free medium. Genome sequencing revealed distinct evolutionary routes for the two treatments. Mutants evolved under combination treatment frequently acquired mutations in the two-component system global regulator gene *parS*, as well as in genes involved in key cellular functions. The sequential treatment instead resulted in mutations in genes encoding antibiotic targets or specific resistance mechanisms. By reconstructing single mutations in the ancestors, we show that the reduced growth rate of combination treatment mutants was partly caused by mutations disrupting amino acid or isoprenoid biosynthesis, translation, or the tricarboxylic acid cycle. These results suggest that combination treatments may provide a means of steering bacterial resistance evolution toward low-fitness resistance genotypes, potentially reducing their competitive ability when antibiotic selection is reduced.

## Introduction

The evolution of multidrug resistance threatens the long-term effectiveness of antibiotic therapy. Most strategies seek to prevent resistance from emerging, yet for chronic infections resistance may be unavoidable. *Pseudomonas aeruginosa* is an opportunistic human pathogen that frequently evolves multidrug resistance during infections by chromosomal mutations. This problem is particularly challenging for cystic fibrosis patients with chronic infections who require long-term treatments with multiple antibiotics [1]. Additionally, progress in developing new antibiotics is slow [2] and antibiotics in development show similar resistance development and resistance mechanisms as those currently in use [3]. Therefore, it is important that use of existing antibiotics is optimized, including using multiple classes of antibiotics either sequentially or in combination [4,5]. Multiple studies have shown the increased effectiveness of such treatments in a laboratory setting, both *in vitro* and *in vivo* [4,6], but results from clinical trials have been mixed [6,7]. While treatments may be effective in the short-term, challenges remain for chronic infections that are not completely eliminated, in which persistent bacterial sub-populations inevitably evolve multidrug resistance in the long term. An alternative perspective is therefore to consider not only whether resistance evolves, but how it evolves. If we accept that multidrug resistance will eventually evolve, an alternative goal would be to steer the evolutionary trajectory so that resistance will evolve in such a way as to maximize trade-offs such as reduced growth rates or collateral sensitivity to other classes of antibiotics.

Evolutionary theory suggests that simultaneous exposure to multiple stresses will result in adaptive multitrait mutations with pleiotropic effects leading to lower fitness in stress-free environments [8–10]. This has been supported by multiple studies [11–15], but the mechanistic details are often unresolved. It is unclear if antibiotic treatments can consistently exploit this principle to shape resistance evolution. One factor is that resistance mutations differ markedly in their consequences for cellular physiology. Target-specific mutations can often provide high-level resistance in *P. aeruginosa* with low or no detectable fitness cost e.g. *gyrA* for ciprofloxacin resistance [16], *fusA1* for tobramycin resistance [17] or reduced influx due to mutations in *oprD* increasing meropenem resistance [18]. In contrast, mutations affecting global regulators, membrane permeability, metabolism or stress-response networks impact multiple cellular processes and are therefore expected to have larger pleiotropic costs. There are also strong links between bacterial metabolism and antibiotic resistance [19,20]. For example, oxygen radical damage play a role in cell death during exposure to bactericidal antibiotics [21,22] although the direct effects of oxidative stress have been debated [23,24]. Increased production of efflux pumps, usually caused by mutations in regulatory genes, is also expected to incur an energetic cost as the pumps use the proton-motive force to function. Mutations in global regulators, including two-component systems like ParR-ParS [25,26] and PhoP-PhoQ [27,28], that change expression of many genes have the potential to increase resistance to multiple antibiotics, but are also expected to have high costs due to pleiotropic effects. These observations raise the possibility that combinations of antibiotics could be used to steer evolution towards resistance mechanisms that are intrinsically costly thereby resulting in mutants that are less competitive when antibiotic selection is removed.

To test if adapting to multiple antibiotics simultaneously results in mutants with reduced fitness in the absence of antibiotics we used *in vitro* experimental evolution. We evolved two different strains of *P. aeruginosa* for multidrug resistance to three clinically relevant antibiotics from different classes using two distinct regimes of experimental evolution. In the combination treatment populations were exposed to all three antibiotics simultaneously, while in the sequential treatment antibiotics were added one at the time. As predicted, we found that the combination treatment leads to evolution of mutants with low growth rates in the absence of antibiotics for both strains. Contrary to our expectations, there were no clear differences in resistance levels between the two treatments. Genome sequencing revealed distinct mutational patterns with the global regulator *parS* frequently mutated in combination treatment clones, while sequential treatments contained mutations in genes encoding proteins directly targeted by experimental antibiotics. The combination treatment also resulted in mutations in key genes involved in central cellular processes, which were the main cause of the slow growth rates in the absence of antibiotics. We suggest that combination treatments could provide an additional advantage as a general way to guide bacterial populations to low fitness genotypes with a reduced ability to compete with sensitive bacteria in the absence of antibiotics.

## Results

### Combination treatment results in mutants with lower growth rates in the absence of antibiotics

We evolved replicate populations of PAO1 and PA14 under either simultaneous exposure to tobramycin, ciprofloxacin, and meropenem (combination treatment) or stepwise exposure to the same antibiotics (sequential treatment). All sequential populations reached the maximum antibiotic concentrations (8×MIC), whereas only 81% of combination populations survived to at least 7×MIC and three PAO1 populations went extinct after reaching only 2× MIC. We selected one clone from each endpoint population for further characterization. The combination treatment consistently selected for clones with reduced growth rate in antibiotic-free conditions (Fig. 1). This pattern was observed for both PAO1 (median 0.84 for sequential vs. 0.35 for combination) and PA14 (median 0.68 for sequential vs. 0.28 for combination) and resulted in significantly lower growth rates than for the sequentially evolved clones (Fig. 1A, PAO1: F = 33.27, df = 1,14, *P* = 4.87 × 10^-5^) (Fig. 1B, PA14: F = 16.214, df = 1,14, *P* = 2.22 × 10^-3^). Sequentially evolved clones grew approximately twice as fast as the combination clones for both genetic backgrounds: 2.20-fold (95% CI 1.64–2.96) in PAO1 and 1.92-fold (95% CI 1.32–2.79) in PA14.

**Fig. 1.**
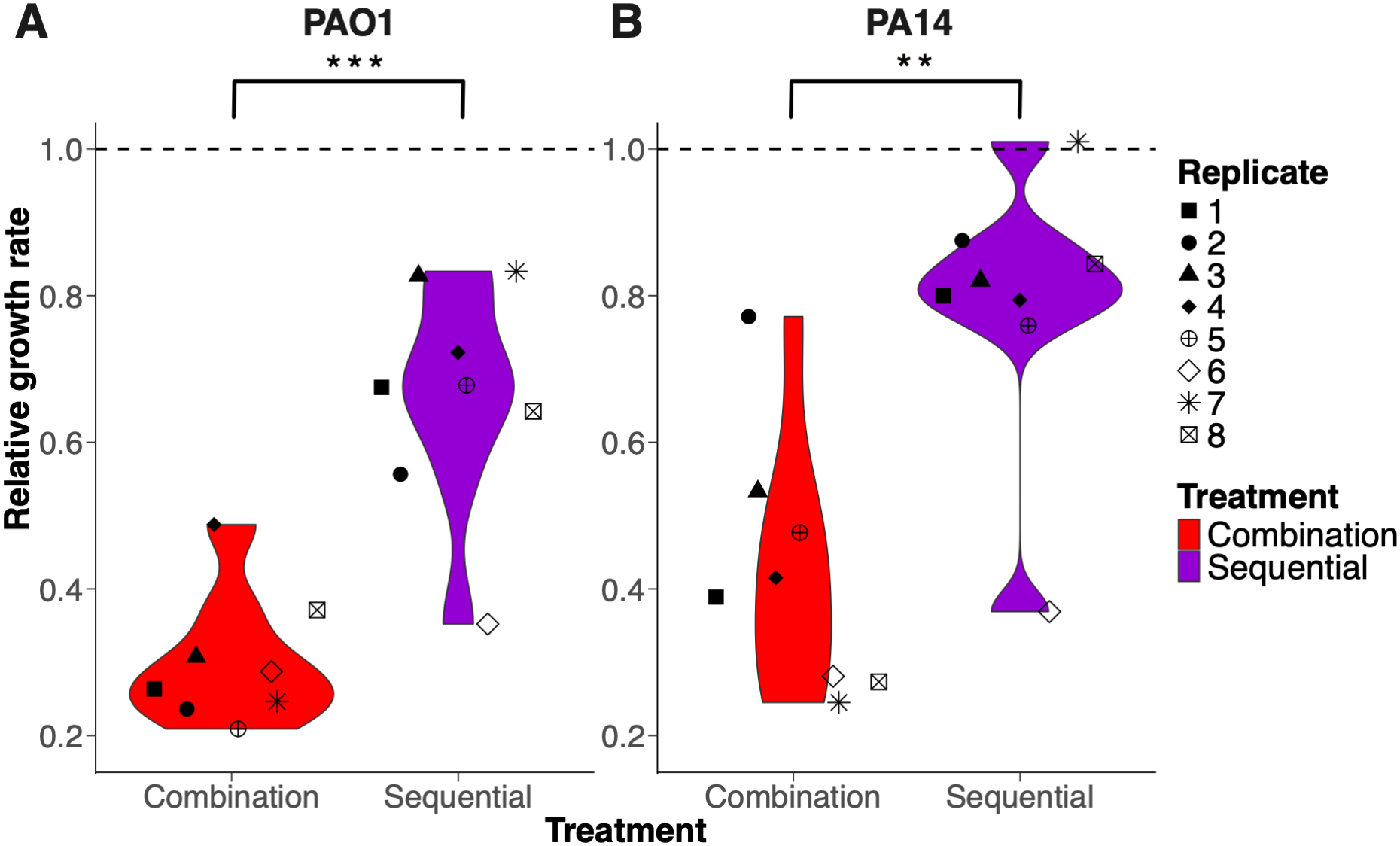
Relative exponential growth rate compared to ancestor in Mueller-Hinton media without antibiotics. (**A)** Clones from replicate populations of PAO1. **(B)** Clones from replicate populations of PA14. Growth rates are normalized to the ancestral PAO1 or PA14 strain (dashed line). Each point represents the mean of three measurements for each replicate, with different symbols given to each of the eight replicates within a treatment. Significant differences between treatments are indicated by brackets and stars (*** = *P* < 0.001, ** = *P* <0.01, ANOVA test on a linear model of log-transformed relative growth rates). Data is available in Table S1.

### Similar resistance patterns after combination and sequential treatments

We hypothesized that combination treatment clones would have lower resistance to the individual experimental antibiotics compared to the sequential treatment clones, as they would use more general resistance mechanisms. To test this, we measured the Minimum Inhibitory Concentration (MIC) for each of the three antibiotics used in the experiment individually as well as for a combination of all three antibiotics. We found that in most cases there are no significant differences between treatments in MIC levels for either of the adaptive antibiotics (Fig. 2A; F < 2.97, df = 1, *P* > 0.11). The exceptions are for tobramycin and ciprofloxacin resistance in PAO1, where resistance for sequential clones was significantly higher than for combination clones (Tobramycin: F = 6.25, df = 1, *P* = 0.024; ciprofloxacin: F = 14.91, df = 1, *P* = 0.0017). It should also be noted that for all antibiotics, almost every clone was able to grow at or above the clinical breakpoint for the different antibiotics, apart from PA14_S6 in ciprofloxacin (Fig. 2).

**Fig. 2.**
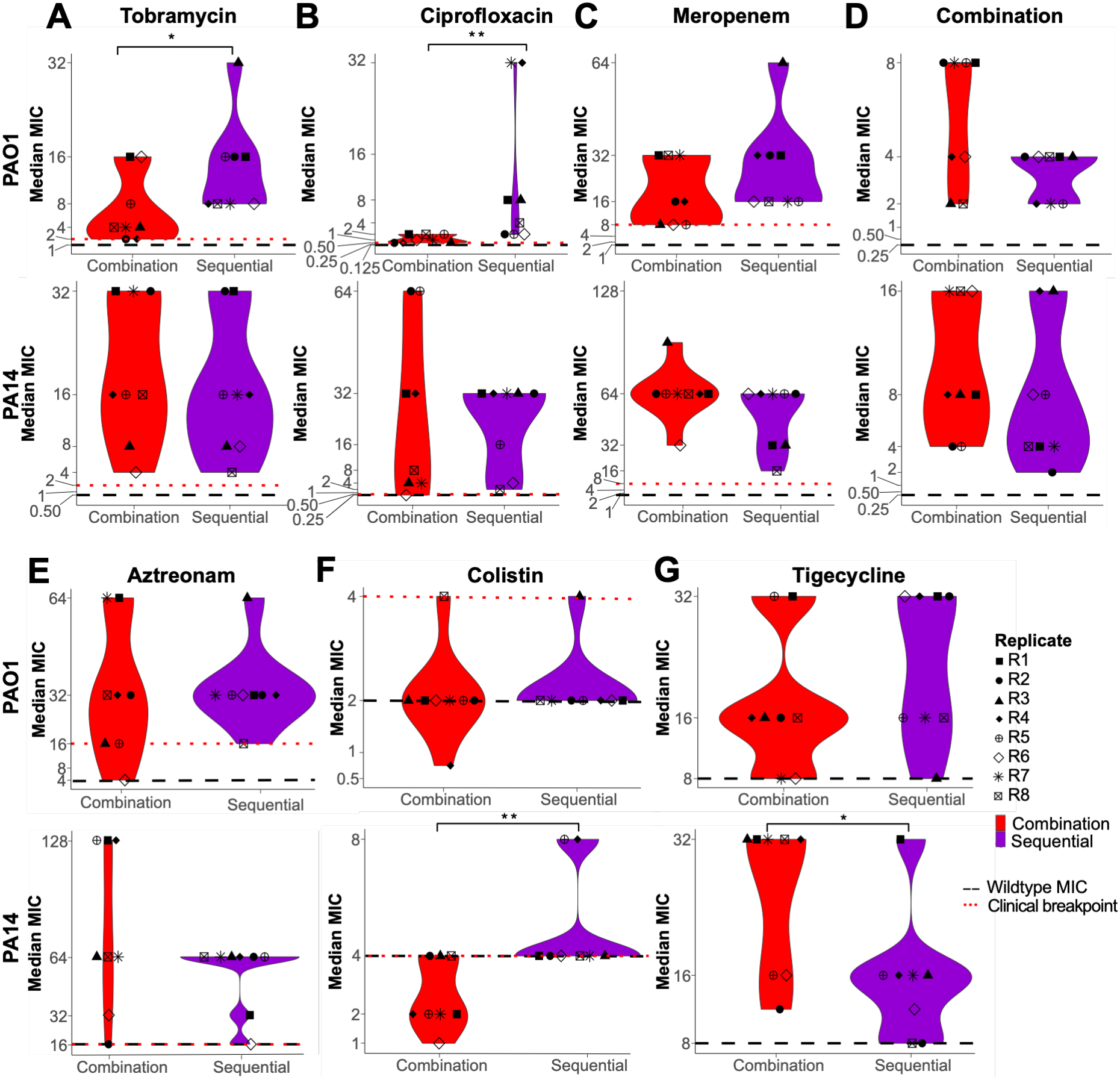
Minimum inhibitory concentration (MIC) measurements show similar resistance patterns between treatments. **A, B,** and **C** show MIC to the antibiotics used during experimental evolution, and **D** for a combination of all three antibiotics. Panels **E**, **F** and **G** show cross-resistance or collateral sensitivity to other classes of antibiotics. Each point represents the median of four measurements made per replicate. Wildtype MIC are the dashed black lines, while clinical breakpoints based on EUCAST values [29] are the dotted red lines. The y-axes show only the MIC values measured as part of the standardized MIC assays. Significant differences between treatments are indicated by brackets and stars (* = *P* < 0.05, ** = *P* < 0.01), all other comparisons are non-significant based on an ANOVA test on a linear model comparing log-transformed MIC values. Source data is available in Table S2.

The combination treatment was expected to lead to an increase in cross-resistance to other classes of antibiotics, but overall there were few significant differences between treatments in cross-resistance to three other clinically relevant antibiotics from other antibiotic classes (Fig. 2B; F < 1.00, df = 1, *P* > 0.33). The exceptions were for colistin resistance in PA14, where resistance for combination clones was significantly lower than for sequential clones (F=11.2, df = 1, *P* = 0.0048), and tigecycline resistance in PA14, where resistance in combination clones increased significantly more than in sequential clones (F = 5.76, df = 1, *P*=0.031).

### Combination treatment results in multidrug resistance by fewer mutations

Whole-genome sequencing revealed that sequentially evolved clones accumulated significantly more mutations than combination-treatment clones (mean 6.9 versus 5.1 mutations per clone; two-way ANOVA, F₁,₂₈ = 5.66, *P* = 0.024). PA14 clones also acquired significantly more mutations than PAO1 clones (mean 6.8 versus 5.2 mutations per clone, F₁,₂₈ = 4.88, *P* = 0.036). This difference was despite one PAO1 strain (sequential clone 1) that acquired a mutation in the DNA mismatch repair gene *mutS*, which is likely to increase its mutation rate and explains why it had 14 mutations. None of the other clones had mutations in known mutator genes. The mutation spectrum was dominated by 92 deletions followed by 68 base pair substitutions and 21 insertions. Only one synonymous mutation was found (in the mutator strain) suggesting that the effect of genetic drift was small despite the risk of small population bottlenecks during transfers to higher concentrations of antibiotics. A summary of the mutated genes is provided in Fig. 3 with detailed results of mutations in Table S3.

**Fig. 3.**
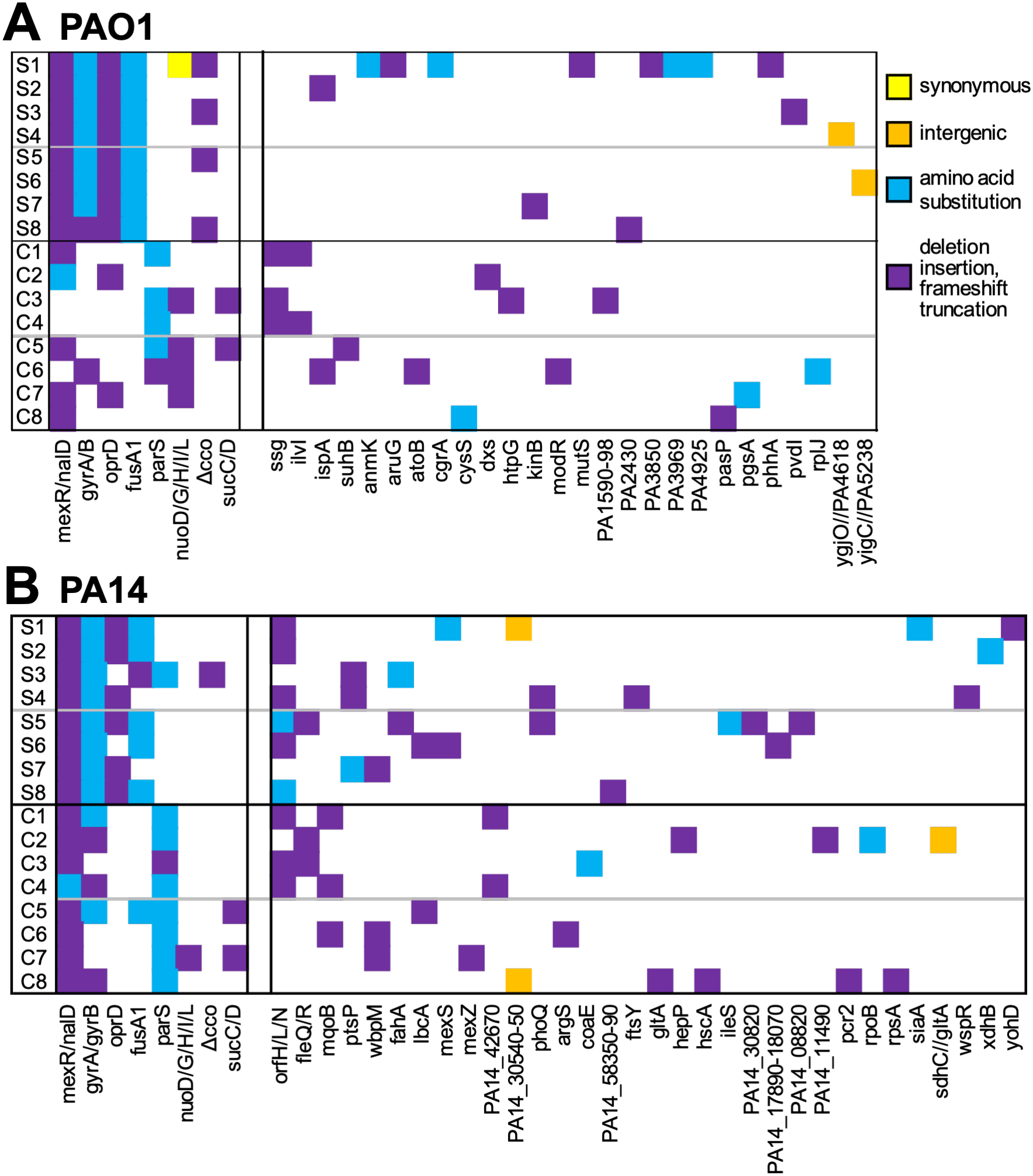
Overview of mutated genes for (A) PAO1 and (B) PA14. Genes involved in the same pathways are grouped together (denoted by a single “/” between each gene). Intergenic mutations are indicated by “//”, while Δ refers to a multigene deletion event. The left part of each plot shows the common set of genes mutated in both PAO1 and PA14. Details are available in Table S3.

### High degree of parallel evolution between PAO1 and PA14

We expected that parallelism at the gene level would be common between strains, with differences occurring primarily between treatments. In general, this was true (Fig. 3 and Table S3). First, *mexR* was the most frequently mutated gene for all treatments/clones, with over 80% (26/32) of clones sequenced containing a *mexR* mutation. Two clones without a *mexR* mutation contained mutations in *nalD*, which acts to regulate the same efflux pump (MexAB-OprM) highlighting the importance of this pathway for resistance.

A particularly common set of mutations in sequentially adapted clones were those related directly to resistance to the experimental antibiotics. For example, *gyrA* and *gyrB*, encoding the ciprofloxacin target DNA gyrase, were found in all sequential clones but only in 6/16 of combination clones. Similarly, mutations in the *fusA1* gene encoding elongation factor G, which is a known mechanism for tobramycin resistance [17], were highly overrepresented in the sequential treatment (PAO1 8 vs 0, PA14 6 vs 1). The same pattern was also observed for *oprD,* which encodes an outer membrane porin that allows for meropenem influx, where mutations were found in most sequential clones but rarely in combination clones (PAO1 8 vs 2, PA14 6 vs 0). Conversely, mutations in the global regulator gene *parS* were found in 13/16 of combination adapted clones but only in 1/16 sequential clones. Mutation in the *orfHLN* genes involved in O-antigen modification were common in PA14, but these genes are not present in PAO1. It is also worth noting the rarity of mutations in other direct regulators of efflux pump expression such as *mexS* (regulating *mexEF-oprN*) and *mexZ (*regulating *mexXY*) which were mutated only once, and a complete lack of mutations in *nfxB*, the negative regulator of the *mexCD-oprJ* operon. Although upregulation of biofilm formation was expected as a general resistance mechanism favored by the combination treatment, there were few mutants predicted to have increased c-di-GMP production with the only examples (*wspR* and *siaA*) found in two PA14 sequential treatment clones.

### A ParS mutation increases resistance but do not explain low growth rate

Mutations in the *parS* gene are highly overrepresented in the combination treatment, suggesting that the larger reduction in growth rate for combination clones (Fig. 1) may, at least partially, be a result of mutations in *parS*. Increased activity of ParS could also potentially increase resistance to all three antibiotics by increasing expression of efflux pump genes *mexXY* and *mexEF-oprN* and reducing expression of *oprD* [30]. To determine the phenotype in the absence of other mutations, we reconstructed a ParS R383H mutation in the PAO1 ancestor. This mutant only had a minor reduction in growth rate (0.94, 95% CI: 0.89– 0.99, Holm-adjusted t-test *P* = 0.012) compared to the ancestor (Fig. 4A) suggesting that mutations in *parS* are not the main cause the reduced fitness for combination clones or that it only reduce growth rate when combined with other mutations. The complex regulatory networks of efflux pumps can potentially lead to epistatic interactions [31] between mutations in regulators like ParS and MexR which co-occur in most combination clones. Therefore, we also created a *parS mexR* double mutant and a *mexR* single mutant and measured their growth rate in the absence of antibiotics. The double mutant had a minor reduction in growth rate (0.95, 95% CI: 0.905–1.002, Holm-adjusted t-test *P* =0.027) (Fig. 4A), similar to the *parS* single mutant. Although the *mexR* mutation did not decrease growth rate further when combined with the *parS* mutation it did have a small, but significant fitness cost, as a single mutant (0.95, 95% CI: 0.910–0.996, Holm-adjusted t-test *P* =0.019). The ParS R383H mutation led to an increase in MIC for ciprofloxacin, meropenem and tobramycin confirming that this single mutation can simultaneously increase resistance to all three antibiotics used (Fig. 4B). The *mexR* mutant had a four-fold increase in resistance to ciprofloxacin and meropenem and the double mutant showed additive effects on resistance for all three antibiotics (Fig. 4B).

**Fig. 4.**
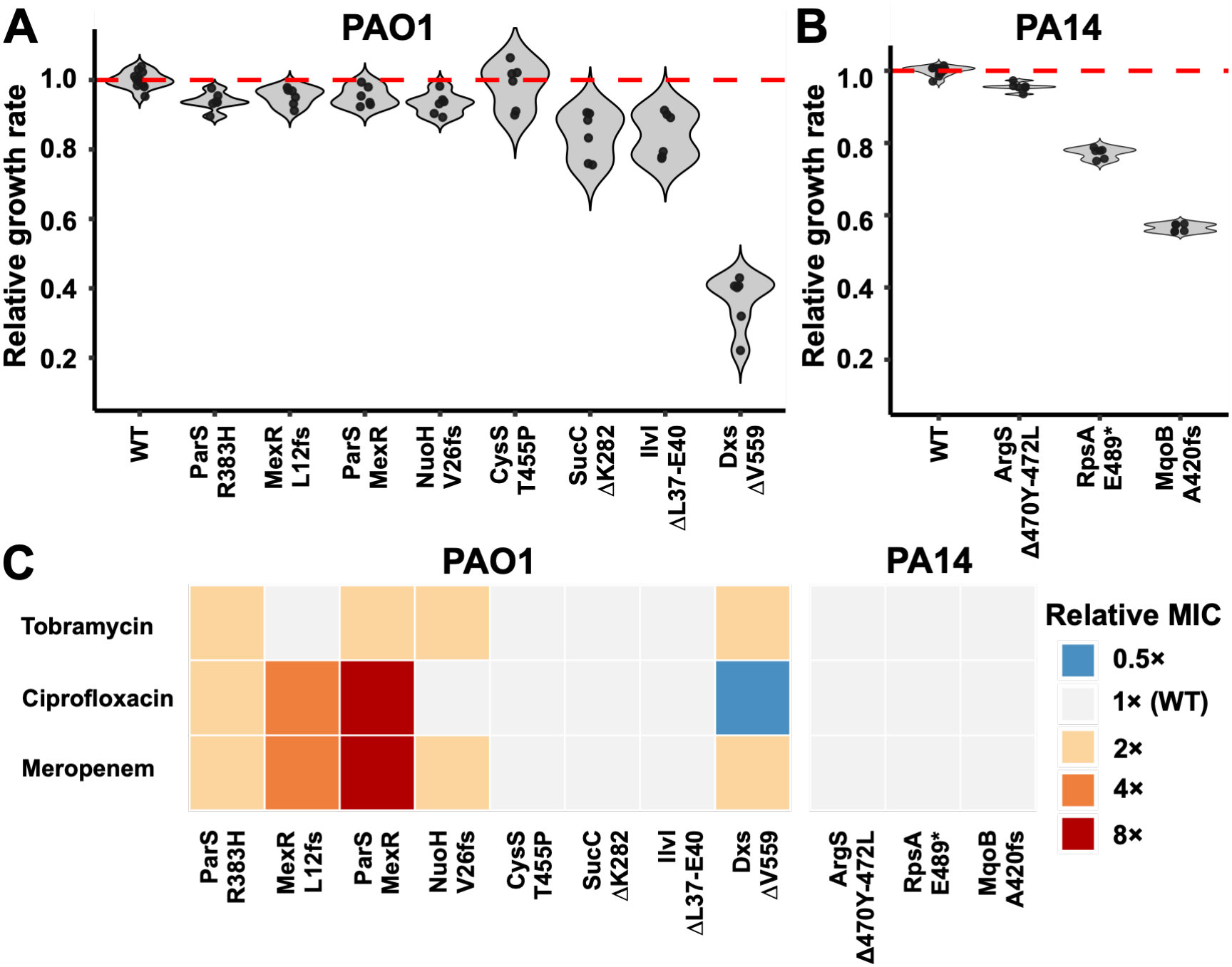
Phenotypes of mutants with single or double mutations reconstructed in the ancestors. (**A**). Relative growth rate for PAO1 reconstructed mutants. (**B**) Relative growth rate for PA14 reconstructed mutants. (**C**) Minimum inhibitory concentration for PAO1 and PA14 reconstructed mutants. Data is available in Table S4.

### Reduced fitness is caused by disruption of central cellular processes

The elimination of the *parS* mutation as a main driver of the decreased growth rate in combination clones coupled with the lack of another common mutation suggests there is no single genetic cause of decreased fitness. Comparing mutational patterns between sequential and combination clones show that mutations in genes involved in central cellular processes including oxidative phosphorylation, amino acid biosynthesis, TCA cycle translation and transcription are almost exclusively present in combination clones (Fig 3, Table S3). Most of these mutations are deletions, frameshifts, or truncations (Fig. 3) which indicate loss of function and suggesting they are likely to cause major disruption of cellular function given the central roles of the mutated genes. We created mutants with single mutations in a subset of these genes in PAO1 and PA14 to determine their effect on growth rates and resistance. Substantial reductions in growth rate (<85% of ancestor) in the absence of antibiotics growth rate were found for PAO1 *dxs*, *ilvI*, *sucC* and PA14 *mqoB*, *rpsA* mutants (Fig. 4A, Fig. 4B, Holm-adjusted Welch’s t-test *P* < 0.02), while the growth rates of PAO1 *nuoH, cysS* and PA14 *argS* were similar to wild type. Most of the mutations did not result in a change in MIC for tobramycin, ciprofloxacin or meropenem, with the exceptions of the PAO1 *dxs* and *nuoH* mutants (Fig 4C). Together, these results indicate that simultaneous exposure to multiple antibiotics selects for mutations that disrupt core cellular functions thereby reducing growth rate in antibiotic-free environments.

## Discussion

A key finding of this study is that simultaneous exposure to multiple antibiotics altered the evolutionary route to multidrug resistance without substantially changing the final resistance phenotype. While multidrug-resistant clones evolved under both treatment regimes, the combination treatment consistently produced mutants with large fitness costs in antibiotic-free environments, whereas sequential treatment selected resistance mutations with smaller effects on growth. These results demonstrate the possibility to steer resistance evolution toward predictable fitness trade-offs and are consistent with evolutionary theory predicting that adaptation to complex stresses favors more pleiotropic solutions than adaptation to simpler stresses. We show that sequential addition of antibiotics results in multidrug resistant bacteria primarily by specific mutations in genes increasing resistance to single antibiotics (*gyrA/B*, *fusA1* and *oprD*) with minor fitness trade-offs in the absence of antibiotics. In contrast, combination treatment overwhelmingly selected mutations in the global regulator *parS* together with mutations affecting central cellular processes.

Contrary to our expectations patterns of resistance were similar between treatments. The sequential treatment did not generally lead to higher resistance levels, and the combination treatment did not result in higher cross-resistance to other classes of antibiotics. The similarity in cross-resistance can be explained to a large degree by the consistent mutations in *mexR*/*nalD* that result in upregulation of the MexAB-OprN efflux pumps, which can extrude both tigecycline and aztreonam [32,33]. Cross-resistance to colistin was rare and the few cases where resistance increased this could potentially be due to mutations in *phoQ* [34] or *pasP* [35].

Reconstruction experiments showed that *parS* increased resistance to all three antibiotics while imposing only a modest decrease in growth. Instead, the largest reductions in growth were caused by mutations involved in amino acid biosynthesis, the tricarboxylic acid cycle, translation and isoprenoid synthesis. This diversity of mutational targets suggests that there is no common mechanistic explanation for why they would be beneficial under a combination treatment, but that adaptation to simultaneous antibiotic exposure may favor physiological states associated with stress tolerance rather than specific resistance mechanisms. This would include mutations that reduce TCA cycle or electron transport chain function which reduce production of reactive oxygen species [22]. Another possible mechanism is the activation of stringent response by reduced amino acid biosynthesis and uncharged tRNAs. The effects of mutations in ribosomal proteins and the isoprenoid biosynthesis pathway are likely to affect multiple processes in the cell and are more difficult to link to a particular stress response mechanism.

Our findings complement those of Barbosa et al. [36], who studied adaptation of *P. aeruginosa* to pairs of antibiotics at constant sublethal concentrations. Similarly to their results, we observed extensive parallel evolution involving efflux regulation, highlighting its importance during multidrug adaptation. However, whereas Barbosa et al. [36] primarily identified regulatory and intergenic mutations associated with efflux expression, the combination treatment used here frequently selected mutations affecting central cellular functions and imposing substantial fitness costs. Interestingly, *parS* evolved repeatedly in both studies. The observation that *parS* mutations reduced growth in antibiotic-free minimal medium in Barbosa et al. [36], but had only modest fitness effects in our reconstructions, suggests that the costs of multidrug-resistance mutations can be highly environment dependent.

The similarities in the most frequently mutated genes between PAO1 and PA14 for both treatments suggest that evolution under strong antibiotic selection is highly repeatable and not strain-specific. The most frequently mutated genes identified here are well-known resistance genes where mutations have been repeatedly found to evolve in-patient during antibiotic treatment [37]. For example, Marvig et al. [38] identified 56 pathoadaptive genes in isolates from individuals with cystic fibrosis who were treated with multiple antibiotics. Among these genes were *mexR*, *nalD*, *gyrA*, *gyrB*, *oprD*, *mexZ*, *mexS*, *wbpM* that were all found to be mutated here as well as multiple mutations in the *fusA1* and *parS* genes. In contrast, mutations in the genes that caused large reduction in growth rate in the absence of antibiotics here were rare in these clinical isolates. One possibility is that when these mutations appear in a population, they cannot compete due to disruptions of key cellular processes that are expected to be important also *in vivo*. However, the environmental conditions experienced during chronic infections are considerably more complex and heterogeneous than those used in controlled laboratory experiments, limiting the generalizability of our conclusions.

Taken together, these results show that it is feasible to steer evolution to low fitness outcomes *in vitro* by using complex stresses that result in use of general resistance mechanisms and reduction of negative effects through activation of stress responses or reduction of lethal effects, which also inescapably carries a fitness cost in the absence of antibiotics. Conceivably, there might also be a lower potential for compensating mutations in combination clones, given that many of the mutations are deletions in key genes that cannot easily be reverted or their function restored. Another potential advantage of steering evolution towards general resistance mechanisms favored by combination treatments is that compensatory evolution in the absence of antibiotics is likely to shift the cell back towards susceptibility, for example by restoration of electron transfer chain function or loss of efflux pumps to reduce costs of overexpression [39]. Our results provide experimental support for the concept of evolutionary steering and suggest that exploitation of fitness trade-offs may provide a complementary strategy for managing antibiotic resistance evolution.

## Materials and methods

### Strain and media

*Pseudomonas aeruginosa* strains PAO1 (GenBank genome AE004091 [40]) and PA14 (GenBank genome CP000438.1 [41]) were used for experimental evolution. *Escherichia coli* DH5α *λpir* was used for cloning. *P. aeruginosa* PAO1 and PA14 were grown in Mueller-Hinton broth (MHB) at 37°C with shaking for experimental evolution and phenotypic characterization. We used Lysogeny broth (LB) to grow *E. coli* and *P. aeruginosa* at 37°C with shaking for genetic engineering using gentamicin (10 mg l^−1^) and kanamycin (50 mg l^−1^) for *E. coli* and 50 mg l^−1^gentamicin for *P. aeruginosa*. Nitrofurantoin (50 mg l^−1^) was used to inhibit growth of *E. coli* donor and helper cells after conjugation and LB without NaCl and 15% sucrose was used for *sacB* counterselection. Solid media consisted of 1.5% agar added to LB or MHB. *E. coli* strains were stored at −80°C in LB with 10% dimethyl sulfoxide and *P. aeruginosa* in −80°C in MH with 10% dimethyl sulfoxide.

### Experimental evolution

*Pseudomonas aeruginosa* PAO1 and PA14 were grown overnight in 1 ml Mueller-Hinton broth without antibiotics in 13 ml polypropylene tubes (TPP #91016) and then serially diluted with 100-fold dilution every 24 h (or 48 h if slow growth) while increasing the concentration of antibiotics. There were eight replicate lines for each strain and treatment. The starting concentration was 0.1× wildtype minimum inhibitory concentration (MIC) and for each treatment eight replicate populations were used. For the sequential treatment the antibiotic concentration was doubled in each step (0.1, 0.25, 0.5, 1, 2, 4, 8 × MIC). For the combination treatment the antibiotics concentrations were increased more slowly after 1 × MIC because otherwise the population went extinct (0.1, 0.25, 0.5, 1, 2, 3, 4, 5, 6, 7, 8 × MIC). If low growth was observed after 24 h the culture was incubated for a further 24 h. If no growth was observed after 48 h the population was restarted from a previously frozen population sample. If no visible growth was observed after 96 hours in three attempts the population was deemed extinct and the last viable time point was used for further characterization. Minimum inhibitory concentrations for PAO1: meropenem 1 mg/l, tobramycin 1 mg/l, ciprofloxacin 0.125 mg/l. MIC PA14: meropenem 1 mg/l, tobramycin 0.5 mg/l, ciprofloxacin 0.25 mg/l.

### Growth curve measurements

Measurements of growth curves for clones were carried out using optical density (OD) at 600 nm every 15 minutes over 24 h at 37°C with shaking. Before this, we isolated a single colony of our strains and grew them overnight in 2 ml of MH broth shaking at 37°C. 10 μl of overnight culture was then inoculated into 290 μl of MH media. Several wells were left blank as negative controls with three replicates per strain and run. Exponential growth rate was estimated as the slope of an ordinary least-squares regression of ln(OD) on time, fitted over a fixed interval of optical density (0.05-0.3 for PAO1 and 0.1-0.4 for PA14). For PAO1_S6 the OD interval was 0.05 because it had an atypical growth curve with temporary decrease in OD after 0.2. Rates were expressed relative to the wild type measured on the same plate. The eight clone means per treatment arm were compared using a one-way linear model fitted on log-transformed relative growth rates, with treatment as a fixed effect, and analyzed separately for each strain background. The model parameters were tested for equal variance with a Fligner-Killeen test. Treatment effects are reported as fold differences with 95% confidence intervals back-transformed from the log scale.

### MIC assays

MIC (Minimum inhibitory concentration) assays were carried out for the three experimental antibiotics separately, a combination treatment with all three antibiotics together and three other antibiotics separately that our strains had not been subjected to during the experiment. To carry out our MIC assays, we first isolated a single colony of our strains and grew them overnight in 2 ml Muller-Hinton (MH) broth shaking at 37°C. The next day, 96-well plates were prepared with a range of concentrations of the antibiotic, based on the ranges listed by EUCAST (https://mic.eucast.org) with 190 μl of MH broth + antibiotic in each well. These wells were inoculated with 10 μl of overnight culture, with four replicates per clone for the range of concentrations. Plates were then sealed with tape to avoid evaporation and grown vigorously shaking at 37°C for 24 h. Wells were then checked by eye, with the MIC recorded as the lowest concentration included with no visible turbid growth. Note – MIC for the combination of antibiotics is based on a value of 1 being the WT value for each strain’s antibiotic (PAO1: Tobramycin = 1 mg/l, Meropenem = 1 mg/l, Ciprofloxacin = 0.125 mg/l; PA14: Tobramycin = 0.5 mg/l, Meropenem = 1 mg/l, Ciprofloxacin = 0.25 mg/l). All other MIC values are listed as the standard 1 = 1 mg/l. Clinical breakpoints plotted are based on EUCAST values (https://www.eucast.org/clinical_breakpoints). MIC assay results were analysed using a linear model of the log2 transformed median MIC for each biological replicate strain. The log-transformed MIC was the response variable, with the treatment as the explanatory variable. These models were tested using an ANOVA test to calculate the significance of the differences between treatments for each antibiotic. Medians of the raw values were plotted for simpler reader interpretation.

### DNA extraction and sequencing

Genomic DNA was prepared in one of two ways. First using the GeneJet Genomic DNA Purification Kit (Thermo Fisher). DNA libraries were prepared for sequencing using the NEBNext Ultra II FS DNA Library Prep Kit for Illumina (New England BioLabs). The DNA libraries were quantified using a Qubit dsDNA HS kit and a Qubit 2.0 Fluorometer (Thermo Fisher). We used a MiSeq system (Illumina) to perform 250-bp paired end sequencing on the prepared libraries (Illumina MiSeq Kit V2 500 cycles). Eight samples (PAO1_S1, PAO1_S2, PAO1_S3, PAO1_S4, PAO1_S6, PAO1_S7, PAO1_S8 and PA14_S1) were sequenced by MicrobesNG, UK. They extracted the DNA by first lysing the cells with 120 μL of TE buffer containing lysozyme (MPBio, USA), metapolyzyme (Sigma Aldrich) and RNase A (ITW Reagents), for 25 min at 37°C. Proteinase K (VWR Chemicals) and SDS (Sigma-Aldrich, Missouri, USA) were then added, followed by incubation at 65°C for 5 minutes. The DNA was then purified using SPRI beads and suspended in EB buffer. DNA concentration was quantified using Quant-iT dsDNA HS (ThermoFisher Scientific) assay. The library preparation was done using a Nextera XT Library Prep Kit (Illumina), followed by sequencing using Illumina NovaSeq 6000 with 250bp paired end sequencing. Complete sequencing data for all evolved clones are available under NCBI BioProject PRJNA1571789.

### Genomic analysis using Geneious and R

Genome alignment against the ancestor reference genome and variant calling was carried out using Geneious Prime version 2023.2. We trimmed the sequencing output data with Geneious using its inbuilt BBDuk v38.84 [42] plugin to remove reads <20 bp or with a quality score <20. Alignment was against reference strains for PAO1 (GCF_000006765.1) and PA14 (GCF_000014625.1) available at https://www.pseudomonas.com/strain/download, using the Geneious mapper with the “medium sensitivity/fast’2 sensitivity and “iterate up to 5 time” fine tuning options. Variants were called in Geneious Prime using a minimum variant p-value of 10^-6^ and minimum strand-bias p-value of 10^-5^ when exceeding 65% bias. Since we conducted sequencing on clones, to avoid interpreting sequencing errors as mutations, we restricted our analysis to variants with frequencies ≥0.85. After variant calling, we then filtered for low coverage calculated by regions two standard deviations lower than the mean coverage across the genome. The variant data was then exported as a csv file to R v4.4.1. In R we removed any variants present in all eight replicates of a treatment, which were assumed to be present in the ancestral genome, as well as further manual curation through Geneious’ genome browser. Several large deletions were identified based on coverage in Geneious Prime’s genome browser. After curation, variants were annotated with gene name manually based on position using data from the Pseudomonas Genome DB [43]. All other annotations were generated using Geneious Prime.

### Genetic engineering

We used a two-step allelic exchange protocol to reconstruct mutations in the ancestor PAO1 and PA14 strains [44]. The protocol used the mobilizable pEX18Gm suicide plasmid (GenBank AF047518.1) and was carried out as previously described [45], except that recipient *P. aeruginosa* strains were grown at 37°C degrees overnight and then heat shocked for 3h at 42°C prior to conjugation. We selected for successful transconjugants using gentamycin and subsequently used sucrose plates for *sacB* counterselection to select for double crossover homologous recombination resulting in loss of the integrated plasmid. Sucrose resistant colonies were checked for loss of gentamycin resistance and the DNA region surrounding the introduced mutation was amplified with PCR and sequenced.

### Statistical analyses and graphs

All statistics and plots are made using R version R 4.5.3 [46], with the following packages: ggplot2 v4.0.3 [47] svglite v2.2.2 [48], tidyr v1.3.1 [49].

## Supporting information

Table S1 Growth evolved

Table S2 MIC

Table S3 Mutations

Table S4 Growth MIC reconstructed

## Acknowledgements

This work has been cleared for public release by Los Alamos National Laboratory (LA-UR-26-30946).

## Author contributions

J.T.P.: conceptualization, data curation, investigation, methodology, resources, writing – review & editing. C.G.: data curation, formal analysis, investigation, methodology, resources, visualization, writing – original draft, Writing – review & editing. A.K.: investigation, methodology, resources, visualization, Writing – review & editing. E.L.: conceptualization, funding acquisition, supervision, writing – review & editing. P.A.L.: conceptualization, formal analysis, funding acquisition, investigation, methodology, resources, project administration, supervision, visualization, writing – original draft, writing – review & editing.

